# Patient-derived transdifferentiated neurons reveal intrinsic pathogenic vulnerabilities in idiopathic Parkinson’s disease

**DOI:** 10.64898/2026.12.18.774428

**Authors:** Raghu Ram Katreddi, Yvonne E. Moore, Derek H. Oakley, Angelica Gaona, Qing Liu, Olga Morozova, Kyong Nyon Nam, Bradley T. Hyman, Jan Stoehr, Melanie S. Brennan

## Abstract

Parkinson’s disease (PD) is a progressive neurodegenerative disorder characterized primarily by accumulation of α-synuclein protein and the degeneration of midbrain dopaminergic neurons resulting in motor impairments. However, PD is also a multisystemic disorder with various non-motor symptoms including sleep disorders, sweating, constipation, hyposmia and skin disease, presenting many years prior to motor symptoms. Most PD cases are sporadic, lacking a family history of the disease, suggesting the importance of age and environmental factors. To further understand these factors in a human, age-relevant context, we established an *in vitro* transdifferentiation model that directly converts patient-derived dermal fibroblasts to pan-neuronal cells with all-in-one REST shRNA-Dox Ngn2 lentivirus. Immunofluorescence and qRT-PCR analyses of transdifferentiated neurons (tNeurons) showed strong downregulation of fibroblast markers and robust expression of neuronal markers including Map2, Tuj1, NeuN, Tau, and SMI 312, 4 weeks post-transdifferentiation. Calcium imaging and multi-electrode array (MEA) experiments showcase that tNeurons become functionally active by 6 weeks of the protocol. Indeed, successful conversion of dermal fibroblasts from 11 independent patients underscores the efficiency and reproducibility of this protocol. To study the impact of disease modeling in patient-derived tNeurons, we further induced a Parkinson’s disease-like signature via overexpression of A53T-GFP tagged lentivirus followed by treatment with PD-pre-formed fibrils (PD-PFFs). This combined insult resulted in significant neuronal death specifically in PD tNeurons but not in control tNeurons, revealing intrinsic vulnerability associated with idiopathic PD.

## Introduction

Aging is a time-dependent decline of cellular functions throughout the lifetime of an organism and is a primary risk factor of neurodegenerative diseases [1, 2]. Epigenetic mechanisms, including DNA modifications, histone modifications and non-coding RNAs, are major hallmarks of neurodegeneration through which age and environmental factors can mediate disease pathology [3, 4]. PD is one such multisystemic and progressive neurodegenerative disease characterized by a prolonged prodromal phase of non-motor symptoms followed by motor decline due to the loss of dopaminergic neurons in the substantia nigra pars compacta. Most PD cases are sporadic, lacking a family history of disease, suggesting the importance of age and environmental factors [5–7]. Mimicking the age-related epigenetic insults of patient-derived cells could help determine the pathophysiology of neurodegenerative diseases like PD. This highlights the importance of creating *in vitro* models that express age and environmental factors relevant to neurodegeneration.

During embryonic development, extrinsic cell signaling pathways and the timely expression of intrinsic transcription factors help differentiate stem cells into specific cell fates. In 2006, breakthrough research in iPSC technology paved the way for researchers to induce pluripotency in patient-derived cells, recapitulating developmental biology in a dish and allowing the generation of specific cellular subtypes. [8–10]. Although these findings significantly improved the identification of familial targets that drive disease biology, the lack of age-related hallmarks in iPSC-derived neurons limits their ability to accurately model idiopathic neurodegenerative diseases such as PD [11, 12]. More recently, multiple studies have established alternative cell reprogramming strategies, where patient-derived cells can be directly transdifferentiated to neurons by skipping the iPSC stage, thus preserving cellular age. Transdifferentiation of human fibroblasts to aged neurons has been accomplished by either overexpression of key transcription factors, micro RNAs or the use of small molecules that activate or inhibit specific signaling pathways [13–18]. Indeed, multiple studies across different neurodegenerative disease areas have revealed that patient-derived transdifferentiated neurons (tNeurons) can aggregate pathogenic protein and recapitulate abnormalities in mitochondria and autophagic functions [19–21]. However, linking the disease modeling in tNeurons to underlying pathological molecular mechanisms and target identification for disease modifying therapies remains underexplored.

Previous studies have converted patient-derived fibroblasts to pan-neuron-like cells or specific neuronal sub types, although the latter approach is more challenging and less efficient. For instance, one study transduced fibroblasts with up to seven transcription factors to convert them to midbrain dopaminergic neurons [20], leading to reduced conversion efficiency and increased neuronal toxicity due to greater number of lentiviruses. In our study, we developed a new all-in-one-lentiviral transdifferentiation protocol, which combines REST shRNA and inducible Ngn2, to efficiently convert multiple aged fibroblast lines from both control and PD subjects to pan-neuronal like cells. Furthermore, we demonstrated that aged pan-neuronal cells can model PD-specific disease signatures by overexpressing A53T-GFP lentivirus followed by the addition of alpha synuclein PD-PFFs. A53T overexpression combined with PD-PFF exposure led to synuclein phosphorylation (pS129) and significant neuronal death, specifically in PD fibroblast lines.

## Results

### All-in-one transgene combined with small molecules successfully transdifferentiate human dermal fibroblasts to neurons

Our goal was to establish a simple all-in-one-lentivirus transdifferentiation strategy using a single lentivirus to reduce cellular toxicity. We designed a new lentivector that expresses REST shRNA under the U6 promoter and Ngn2 transcription factor expression under a tightly regulated, doxycycline-inducible TRE promoter [16, 22]. The vector contains an EFS promoter driving the expression of rtTA along with puromycin resistance for selection of transduced cells (Figure 1B). The REST shRNA element reduces the expression of REST gene in target cells and significantly enhances the conversion efficiency [16]. For initial protocol standardization, we used control dermal fibroblasts from a 35-year-old female subject (Lonza, Switzerland) to transduce REST shRNA-Dox Ngn2 lentivirus and select via puromycin. Selected fibroblasts were re-plated on Matrigel-coated 96-well plates in Neuronal conversion media (NCM) along with doxycycline to activate Ngn2 expression. In addition, a combination of small molecules was included for the first 2 weeks of transdifferentiation to inhibit BMP, and TGF beta signaling, activate SHH, and Wnt signaling pathways, and to enhance cAMP levels to increase the neuronal conversion efficiency (Figure 1A). Starting the second week of conversion, cultures were switched to Neuronal maturation media (NMM) to further mature the converted neurons. Within the first 1-2 weeks of transdifferentiation, we observed significant changes in the cell body shape and overall morphology from spindle shape to neuronal-like cells (Figure 1C). At 4 weeks, immunofluorescence showed that cells were positive for various neuronal markers including Map2 (45.21±0.92%), Tau (47.63±0.29%), and NeuN (47.32±0.38%) (mean±SEM) (Figure 1D, E, G). Notably, double immunofluorescence staining of NeuN and Phalloidin was able to distinguish neuronal versus non-neuronal cells that failed to convert in culture. Additionally, Ngn2 and NeuN double immunofluorescence showed that even though most cells expressing Ngn2 (61.63±0.54% mean±SEM) converted to neurons, Ngn2+ non-converting fibroblasts still existed (Figure 1E). Expression of the axonal marker, SMI 312, along with Map2+ dendritic expression showcased the neuronal complexity of the converted cells (Figure 1F). To confirm the permanent change in cell fate and its dependence on Ngn2 expression at later stages, we removed doxycycline after 4 weeks and maintained the cultures for another 2 weeks with only NMM and growth factors. At 6 weeks, tNeurons were still positive for neuronal markers including Map2 and Tuj1, but not Ngn2 (Figure S1 A, B). To further determine the temporal expression of neuronal markers during fibroblast transdifferentiation, we performed qRT-PCR on the induced neurons at 2 and 4 weeks. Interestingly, neuronal and synaptic markers such as Neurod1, Map2, NeuN, Syn1 and VGlut1, were expressed as early as 2 weeks and elevated at 4 weeks (Figure 1H, I).

**Figure 1:**
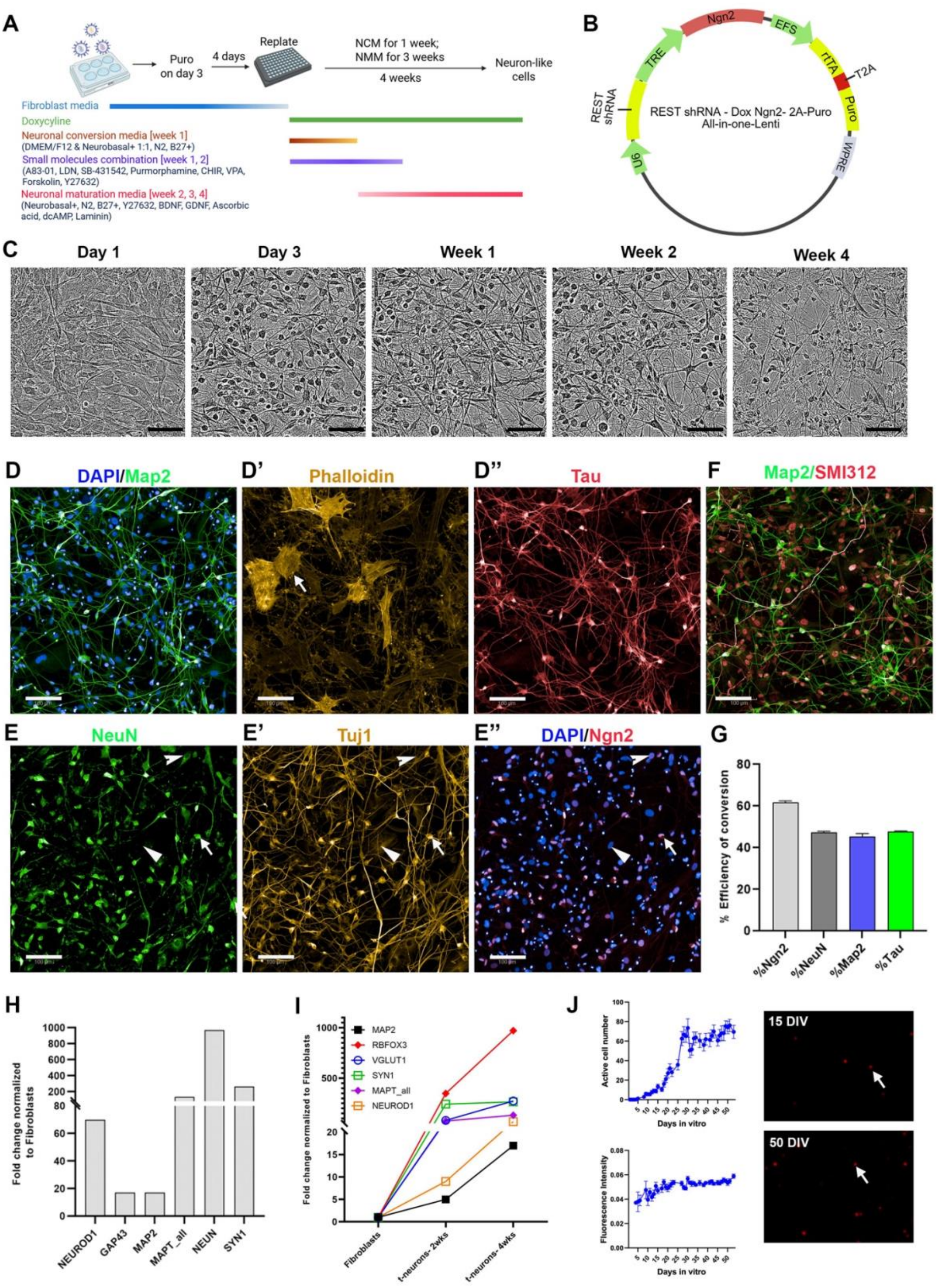
REST shRNA-Dox Ngn2 lentiviral system efficiently transdifferentiates adult human dermal fibroblasts into neurons. **A)** Schematic illustration of transdifferentiation protocol including timeline, media and small molecule combination. **B)** Schematic of all-in-one lentiviral design inducing the expression of REST shRNA and Ngn2 transgenes. **C)** Phase contrast images of human dermal fibroblasts as they undergo conversion towards neurons throughout the protocol. **D-D’’)** Triple immunofluorescence of MAP2, Phalloidin and TAU on the converted neurons at 4-week stage of the transdifferentiation. Arrow indicates the fibroblast that didn’t convert to neuron. **E-E’’)** Triple immunofluorescence of NEUN, TUJ1 and NGN2 on the converted neurons at 4-week stage. Arrow indicates the Ngn2 expressing cell that is positive for TUJ1 and NEUN neuronal markers. Arrowhead marks the cell that lack NGN2 and other neuronal marker expression. Notched arrow highlights the NGN2 positive cell without TUJ1 or NEUN expression that failed to convert to neuron. **F)** Double immunofluorescence of MAP2 and SMI312 shows the expression of dendritic and axonal marker expression in the converted neurons at 4-week stage of the transdifferentiation. **G)** Bar plot shows % cells expressing NGN2 and other neuronal markers at 4-week stage of the protocol. **H)** Bar plot shows qPCR expression analysis of neuronal markers in the converted neurons at 4-week stage of the protocol. **I)** Bar plot comparing qPCR expression analysis of neuronal markers at 2-week vs 4-week stage of the transdifferentiation. **J)** Calcium imaging analysis demonstrating functional activity of converted neurons (arrow pointed cells). Number of active cells increase at 50 days compared to 15 days *invitro*. All bright field and immunofluorescence images were acquired at 10x and calcium imaging was acquired at 4x. Scale bars represent 100 µm.

Importantly, we were able to demonstrate that the transdifferentiated neurons were functionally active. To address this, we used two complimentary approaches: single cell Ca^2+^ imaging and multielectrode array (MEA). Single cell Ca^2+^ imaging was captured using Incucyte technology. This captures activity-induced changes in fluorescence after lentiviral transduction with an mRuby-based genetically encoded Ca^2+^ indicator. 3-minute recording of fluorescence dynamics were then captured once per day for each well. A substantial increase in the number of active neurons was detected over the course of the 50-day recording period, with corresponding increase in fluorescence intensity indicating stronger neuronal firing as the neurons further develop (Figure 1J, Supplementary Movie1). To further characterize the activity of these transdifferentiated neurons, we took longitudinal MEA recordings co-cultured with mouse astrocytes (Figure S1C). These cultures reliably fired action potentials by 4 weeks post-plating and developed more complex bursting activity over the next 3 weeks which is indicative of a more mature neuronal activity profile (Figure S1D, E, Supplementary Movie2). Collectively, these data support the conclusion that the REST shRNA-Dox Ngn2 all-in-one lenti protocol is effective in converting adult human fibroblasts into pan-neuronal cells with the appropriate molecular and functional profiles.

### Efficient conversion of aged patient-derived fibroblasts to neurons

Previous studies using patient fibroblasts were limited by variability in parameters such as passage number, skin biopsy collection site, sex, and biopsy collection protocol, all of which can inherently affect transdifferentiation efficiency. To better control this variability, we collaborated with the Massachusetts Alzheimer Disease Research Center (Massachusetts, USA) and received same-sex (male) patient-derived fibroblasts that were collected postmortem from the upper thigh. All fibroblasts were collected using a common protocol and transdifferentiation was performed on expanded fibroblasts with low passage number between P3 to P5. To investigate whether these patient-derived fibroblasts could efficiently convert to neurons, we performed our transdifferentiation protocol on control (n=5) and PD fibroblast lines (n=6) (Figure 2A, B). We selected PD patient fibroblasts for transdifferentiation based on minimal or no Alzheimer’s disease comorbidity, similarity in clinical diagnosis, and donor ages aligned to the control group (control group age = 89.16±0.47%; PD group age = 83.5±1.8% mean±SEM) (Table 1). After 4 weeks post transdifferentiation, fibroblasts from both groups efficiently converted to neurons without any significant differences in % Ngn2 (control group 79.53±3.55%; PD group 82.26±2.34%) or % NeuN expression (control group = 74.68±5.36%; PD group = 76.01±3.41% mean±SEM) (Figure 2C, D; Figure S2A). To further characterize neuronal conversion, we conducted qRT-PCR on tNeurons and their corresponding fibroblasts. At 4 weeks, qRT-PCR analysis of tNeurons showed downregulation of fibroblast markers (ITGB1, CD164, COL1A1, FSP1, REST) and upregulation of neuronal precursor markers (NEUROD1) and other immature, and mature neuronal markers (DCX, GAP43, NEUN, MAPT). Additionally, tNeurons expressed adult specific MAPT 4R isoform and synaptic markers including VGLUT1, SYN1 and SYP (Figure 2E), suggesting age-related maturation. Furthermore, immunofluorescence on fibroblasts and their corresponding tNeurons showed γ-H2AX positive foci in their nuclei suggesting the maintenance of age-associated cellular markers following conversion (Figure 2F). Interestingly, we did not see differences in γ-H2AX positive foci between control and PD fibroblasts (number of spots per area of nucleus; control group = 0.0036±0.00052; PD group = 0.0039±0.00035 mean±SEM). Notably, qRT-PCR analysis did not indicate commitment to any specific neuronal subtype, as tNeurons expressed markers associated with multiple neuronal subtypes including excitatory (VGLUT1, TBR1), Cholinergic (CHAT), and inhibitory neuron markers (SST, PVALB) rather than expressing a specific subtype markers (Figure S2B). Overall, these results demonstrate that our transdifferentiation protocol efficiently converts aged patient-derived fibroblasts into pan-neuronal like cells while preserving hallmarks of cellular aging.

**Figure 2:**
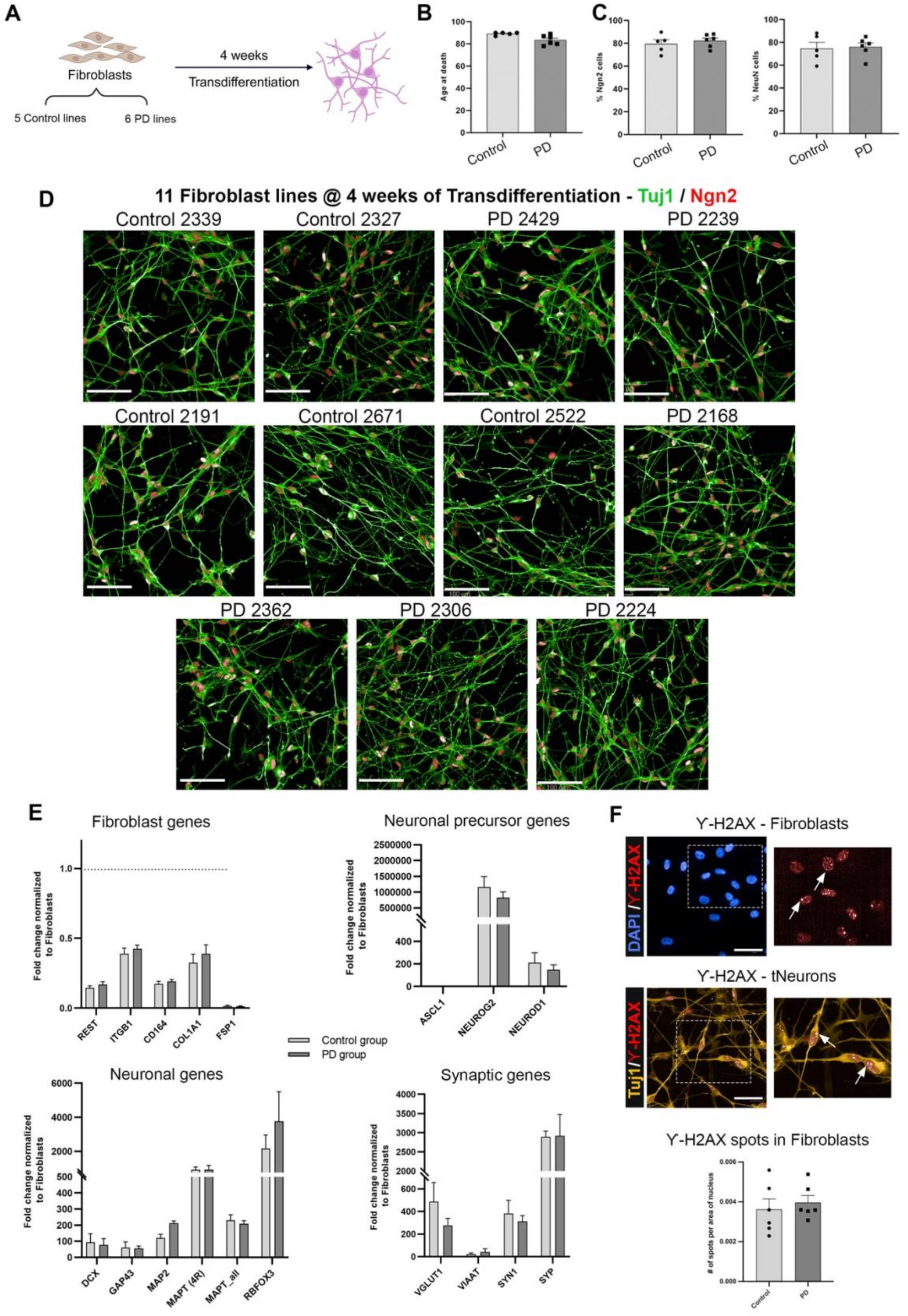
Transdifferentiation protocol efficiently converts aged patient-derived fibroblasts to neurons. **A)** Experimental overview depicting the transdifferentiation timeline and the number of patient lines used in the experiment. **B)** Bar plot showing the ages at postmortem biopsy collection for control and PD groups. **C)** Bar plot showing percentage cells expressing Ngn2 transgene and neuronal marker NeuN in control and PD groups at 4-weeks stage of the protocol. **D)** Double immunofluorescence of Tuj1 and Ngn2 in all 11 patient lines at 4-week stage of the transdifferentiation. Arrow highlights the fibroblast that didn’t convert to neuron. Scale bars represent 100 µm.**E)** Bar plot showing qPCR analysis of various fibroblast and neuronal markers in the converted neurons at 4-week stage of the transdifferentiation. **F)** γ-H2AX immunofluorescence in patient dermal fibroblasts (top); Double immunofluorescence of TUJ1 and γ-H2AX in corresponding converted neurons (bottom). Arrows highlight γ-H2AX foci retained from fibroblasts into neurons during transdifferentiation. Scale bars in represent 50 µm.

**Table 1.**

| **ADRC Number** | **Age at Death** | **Sex** | **LBD Braak** | **NPDX1** | **NPDX2** | **NPDX3** | **NPDX4** | **AD Braak Stage** | **Neuritic Plaques** | **Thal Stage** | **PMI** |
|---|---|---|---|---|---|---|---|---|---|---|---|
| 2168 | 89 | Male | 5 | LBD | CVD |  |  | 0 | None | 0 | 33 |
| 2306 | 86 | Male | 4 | LBD | CVD |  |  | II | None | 0 | 12 |
| 2362 | 80 | Male | 4 | LBD | CVD |  |  | I | Sparse | 1 | 24 |
| 2224 | 78 | Male | 4 | LBD | CVD | Tauopathy Unspecified |  | II | None | 0 | 24 |
| 2429 | 81 | Male | 4 | LBD | CVD |  |  | II | None | 0 | 48 |
| 2239 | 87 | Male | 4 | LBD | Hippocampal Sclerosis (HS) | Alzheimer's Disease Neuropathological Changes (ADNC) | CVD | III | Moderate | 3 | 47 |
| 2191 | 87 | Male | N/A | Control | CVD | Alzheimer's Disease Neuropathological Changes (ADNC) |  | II | Sparse | 3 | 21 |
| 2327 | >=90 | Male |  | Control | CVD | Acute Hypoxia | Cavernous angioma | II | Sparse | 3 | 36 |
| 2274 | 89 | Male | 0 | Control | CVD | Alzheimer's Disease Neuropathological Changes (ADNC) |  | II | None | 2 | 36 |
| 2339 | >=90 | Male | 0 | Control | Infarcts (INF) | Acute Hypoxia | CVD | I | None | 0 | 86 |
| 2671 | 89 | Male | 0 | Control | Arteriolosclerosis | Primary Age-Related Tauopathy (PART) |  | II | None | 0 | 28 |
| 2522 | >=90 | Male | 0 | Control | Tangle Only ADNC | Arteriolosclerosis |  | 0 | None | 0 | 26 |

NPDX - Neuropathologic diagnosis; LBD - Lewy body disease; CVD - Cerebrovascular disease; Thal stage - Thal beta amyloid stage; PMI - postmortem interval in hours

Maintaining the long-term cultures is important for modeling disease signatures and investigating the pathological mechanisms underlying the neurodegenerative disease. Notably, when aged tNeurons were maintained beyond 4 weeks, we observed formation of droplet-like structures in the cultures, with marked line to line variability (Figure S3 B; Figure S4). Subsequent transduction experiments with GFP lentivirus revealed that only non-converting fibroblasts, based on their morphology, showed these droplet-like structures (Figure S3C). To assess if astrocytes could support in maintaining long-term cultures, we added mouse astrocytes to transdifferentiated neuron culture at 2-week stage and maintained for 3 additional weeks (Figure S3A). Interestingly, the astrocyte addition prevented the formation of droplet-like structures, suggesting that the presence of a glial layer may help suppress the differentiation of non-converting fibroblasts (Figure S3D; Figure S4).

### Disease modeling in tNeurons uncover intrinsic pathogenic vulnerabilities in idiopathic Parkinson’s disease

Previous studies have shown that patient-specific tNeurons recapitulate key neurodegenerative disease signatures, including toxic protein aggregation, and impairments in the cellular functions such as autophagy [19–22]. To determine whether there are inherent differences in autophagy between control and PD tNeuron groups, we treated fibroblasts and tNeurons with Bafilomycin, a V-ATPase blocker that inhibits autophagosome and lysosomes fusion. After 4 hr and 16 hr of Bafilomycin treatment in fibroblasts and tNeurons respectively, no significant differences were observed in p62 and LC3B fold changes relative to DMSO between control and PD groups (Fibroblasts – p62 fold change -control group 2.90±0.31%, PD group 3.09±0.45%; LC3B fold change -control group 2.75±0.16%, PD group 2.71±0.15% mean±SEM) (tNeurons – p62 fold change - control group 4.63±0.9%, PD group 4.26±0.31%; LC3B fold change - control group 6.24±0.87%, PD group 7.28±1.64% mean±SEM) (Figure S5).

The accumulation of alpha-synuclein (α-syn) aggregates in neuronal cell bodies and neurites is a hallmark of PD pathology. Interestingly, even though tNeurons showed slight increase in the SNCA expression in qRT-PCR (Figure S2B), immunofluorescence didn’t show endogenous α-syn expression even at 6-weeks of the protocol. To induce PD-associated pathology, we transduced tNeurons from both control and PD groups with mutated A53T–GFP lentivirus at 3-weeks of maturation (Figure 3A). Approximately 70% of neurons were successfully transduced with A53T-GFP and, no significant differences between control and PD groups were observed (control group 69.03±6.30%; PD group 69.75±5.79% mean±SEM) (Figure 3B, C). After 4 days of A53T-GFP transduction, cells were treated with PBS or PD-PFFs at a concentration of 2µg/ml to induce α-syn aggregation. Parallel experiments were performed with control-GFP lentivirus followed by treatment with PBS or PD-PFFs to assess whether aggregation could occur without the A53T transgene. Via image analysis, we quantified the fold change in MAP2 positive area in PD-PFF-treated cells relative to PBS condition. In control-GFP transduction experiments, pS129 immunoreactivity was not detected in both PD-PFFs and PBS conditions at 2 weeks and 4 weeks post PFF treatment. Moreover, no differences in MAP2 area were observed between control and PD groups (At 2 weeks -control group 1.11±0.07%, PD group 0.98±0.01% fold change; At 4 weeks - control group 1.20±0.16%, PD group 1.06±0.08% fold change mean±SEM) (Figure 3D, E, F). Overall, these results indicate that tNeurons do not show α-syn aggregation even following PD-PFF treatment which could be due to lack of endogenous α-syn expression.

**Figure 3:**
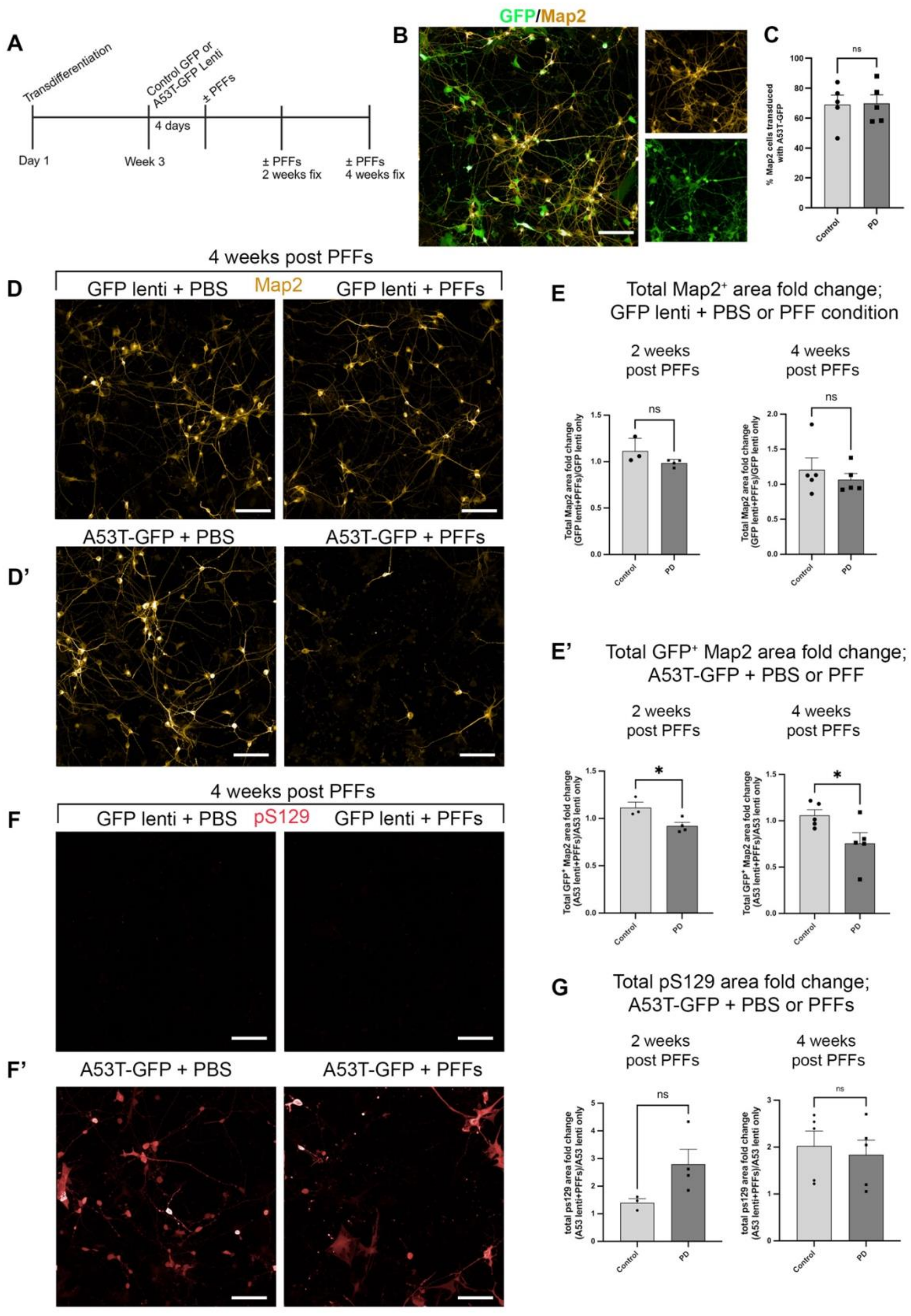
Modelling a PD-associated signature in tNeurons unveils the vulnerability in the idiopathic PD group. **A)** Schematic showing the timeline of the experiment. During week 3 of the protocol, converted neurons were transduced with either control GFP lentivirus or mutated A53T-GFP tagged lentivirus to all 11 patient lines. After 4 days, neurons were treated with either PBS or PD-PFFs and cells were fixed at 2 weeks and 4 weeks post PFF treatment. **B)** Double immunofluorescence of GFP and MAP2 in transdifferentiated neurons treated with A53T-GFP tagged lentivirus. **C)** Bar plot showing no differences in the percentage MAP2 cells induced with A53T-GFP lentivirus between control and PD groups. **D)** MAP2 immunofluorescence of tNeurons transduced with control GFP lentivirus and ± PFFs at 4 weeks post PFF treatment. **D’)** MAP2 immunofluorescence of tNeurons transduced with A53T-GFP lentivirus and ± PFFs at 4 weeks post PFF treatment. **E)** Bar plot showing fold change of total MAP2 area ± PFFs when tNeurons were transduced with control GFP lentivirus. **E’)** Bar plot showing fold change of GFP transduced MAP2 area ± PFFs when tNeurons were transduced with A53T-GFP lentivirus. **F)** pS129 immunofluorescence of tNeurons transduced with control GFP lentivirus and ± PFFs at 4 weeks post PFF treatment. **F’)** pS129 immunofluorescence of tNeurons transduced with A53T-GFP lentivirus and ± PFFs at 4 weeks post PFF treatment. **G)** Bar plot showing fold change of pS129 area ± PFFs when tNeurons were transduced with A53T-GFP lentivirus. Only GFP^+^ MAP2^+^ area was considered for this analysis. Scale bars represent 100 µm.

In contrast, in A53T-GFP transduced tNeurons, pS129 signal was detected in both PBS and PD-PFFs conditions (Figure 3F’). At the 2-week time point, an upward trend in pS129 positive area was observed in PD tNeurons compared to control tNeurons, suggesting enhanced aggregation in PD tNeurons (At 2 weeks -control group 1.40±0.14%, PD group 2.79±0.53% fold change mean±SEM). However, by 4-weeks, these differences in pS129 area were no longer observed between control and PD groups (At 4 weeks -control group 2.40±0.49%, PD group 2.00±0.37% fold change mean±SEM) (Figure 3G). Notably, GFP transduced MAP2 area analysis at both 2- and 4-week time points revealed a significant reduction in neuronal area in PD group compared to control group (At 2 weeks -control group 1.11±0.05%, PD group 0.92±0.03% fold change; At 4 weeks - control group 1.05±0.05%, PD group 0.75±0.11% fold change mean±SEM) (Figure 3D’, E’). Interestingly, in one specific PD patient-derived line, drastic cell death was observed at the 4-week time point, suggesting differences in vulnerability in the sporadic PD group (Figure 3D’). The lack of pS129 fold change differences between the control and PD groups at 4 weeks could be due to pronounced cell death observed specifically in the PD group. Overall, these results indicate that disease modelling, including A53T-over expression combined with PD-PFF exposure, reveals increased neuronal vulnerability in the PD tNeurons compared to controls.

## Discussion

PD is a multisystemic disease presenting with α-syn aggregation in the CNS along with multiple peripheral organs contributing to motor and non-motor symptoms, respectively. [23]. For instance, skin biopsies of PD patients show pS129 positive immunoreactivity in the peripheral nerves, which is an established diagnostic tool for PD [23–25]. Several studies have also identified cellular dysfunction in dermal fibroblasts from both familial and sporadic PD patients, highlighting the importance of investigating patient-derived non-neuronal cell types that retain age-related characteristics [26–29]. Nevertheless, most disease modifying therapies for PD continue to target aggregated α-syn, leaving a critical unmet need for early-stage treatment strategies that address how key risk factors such as aging and environmental exposures can initiate α-syn aggregation. Because rodent models and patient-derived iPSC models do not capture these risk factors, direct transdifferentiation of patient-derived fibroblasts to neurons offers an age-relevant model system to study neurodegenerative diseases like PD. Previous studies have transdifferentiated fibroblasts into midbrain dopaminergic neurons, a vulnerable cell type in PD, however this remains challenging as this conversion typically requires the expression of many transcription factors [20]. To overcome this limitation, we transdifferentiated patient derived fibroblasts to a pan-neuronal cell type and subsequently demonstrated the ability to induce PD disease signatures to study pathological mechanisms.

Previous approaches to transdifferentiate fibroblasts to pan-neuronal cells have relied on a combination of two to three transcription factors or micro RNAs [15, 16, 18, 30]. In this study, we developed a simplified transdifferentiation protocol using a single transcription factor, Ngn2, along with REST shRNA in an all-in-one lentivirus combined with small molecules that aid the neuronal conversion. The reduced vector size ensures efficient transduction and high conversion efficiencies in aged patient-derived dermal fibroblasts. The Ngn2 transcription factor is most widely used to differentiate iPSCs to neurons but is never used alone in direct conversion protocols [31]. In addition, we included REST shRNA to further knockdown REST expression, as it has been shown to act as a reprogramming barrier in fibroblasts [16]. In this study, by 4 weeks of the transdifferentiation protocol, both qRT-PCR and immunofluorescence analyses demonstrated the expression of multiple neuronal markers and components of synaptic machinery in the converted neurons. In addition, by 6 weeks of the protocol, functional characterization using calcium imaging and MEA recordings identified that tNeurons were spontaneously active with characteristic spikes and bursts (Figure 1, Figure S1, Supplementary Movie1, Movie2). We further showcased that the protocol robustly converts many patient-derived fibroblast lines, aged 80 to 90 years, from both control and PD fibroblasts into tNeurons (Figure 2, Figure S2). Notably, collaboration with Massachusetts Alzheimer Disease Research Center at MGH ensured less variability in patient parameters such as donor sex, fibroblast collection site and passage numbers, all of which commonly influence the conversion efficiencies. In addition, strong upregulation of MAPT 4R isoform detected by qRT-PCR and maintenance of γ-H2AX foci further demonstrated that the tNeurons preserve adult-stage molecular features (Figure 2E F). The pan-neuronal nature of the tNeurons was further demonstrated by qRT-PCR expression of markers associated with multiple neuronal cell types rather than commitment to a specific subtype (Figure S2B). However, further validation at the protein levels is needed to confirm the qRT-PCR results. Interestingly, although qRT-PCR showed a slight increase in SNCA expression, immunofluorescence did not detect endogenous α-syn protein expression in the tNeurons. Notably, in our model, healthy tNeuron cultures were successfully established even though we didn’t include FACS or MACS sorting to culture only the neuron converting cells. However, during long-term cultures, we identified non-neuronal cells that failed to convert to tNeurons form droplet-like structures (Figure S3 B, C). We further demonstrated that co-culturing tNeurons with mouse astrocytes prevented the formation of these structures, thereby supporting long-term culture maintenance and enabling long-term MEA recordings (Figure S1E, S3, S4). Collectively these results showed that we established a robust and functional pan-neuronal transdifferentiation protocol with high conversion efficiencies in aged patient lines.

Autophagy is a multi-pathway process responsible for degradation of toxic proteins and damaged organelles thereby maintaining cellular homeostasis. Measuring autophagic flux of cells by monitoring autosomal proteins like LC3B and p62 could be one way to determine autophagy dysfunction [32]. Previous studies have reported impaired autophagy in the tNeurons derived from patients with various neurodegenerative diseases [20, 21, 33]. In this study, inhibition of autophagic flux with BafilomycinA in both patient fibroblasts and tNeurons resulted in overall increases in LC3B and p62 relative to DMSO suggesting inhibition of autophagolysis. However, no significant differences in autophagic flux were observed between control and PD groups (Figure S5). This could be due to inherent differences in our transdifferentiation protocol compared to other studies, as transducing with more lentiviruses could add more cellular stress. In addition, unlike other studies, PD fibroblasts in our study didn’t show increased γ-H2AX foci, a DNA damage marker, compared to control group. These findings prompted us to question whether modeling PD disease signatures in the tNeurons was needed to reveal the vulnerability of the PD group. As the tNeurons in our study don’t express endogenous α-syn, we transduced tNeurons with A53T-GFP transgene to artificially express a mutated form of α-syn followed by treatment with PBS or PD-PFFs. Interestingly, this approach unveiled the vulnerability of PD tNeurons compared to control tNeurons. A significant reduction in MAP2 area was observed in the PD group when tNeurons were transduced with A53T lentivirus followed by PD-PFF treatment (Figure 3). Interestingly, one PD line showed a drastic loss of neurons compared to the other PD lines at 4 weeks post-PFF treatment, suggesting differential susceptibility in pathology across patient lines. This further highlights the importance of including more patient-derived lines to the study as individual patients may exhibit distinct pathological profiles. Notably, this MAP2 reduction was not observed in A53T transduced tNeurons with PBS treatment.

These findings raise important questions that warrant further investigation. Firstly, expanding the A53T lentiviral and PD-PFF experiments to include additional PD patient-derived lines and extending the PD-PFF study timeline may facilitate the identification of lines with differential susceptibility to α-syn-mediated neuronal death. Further investigation into the role of regulated cell death mechanisms, like apoptosis and ferroptosis, in tNeuron PD-PFF experiments, would provide valuable mechanistic insights [33, 34]. In addition, incorporating MEA and calcium imaging approaches into the PD-PFF experiments could determine if early functional changes in tNeurons precede neuronal death. Finally, given the established role of astrocytes in α-syn metabolism, extending these experiments to tNeuron-astrocyte co-cultures could provide further insight into the contribution of astrocytes to α-syn pathology, besides supporting the long-term maintenance of neuronal cultures [35]. Overall, this study represents a simplified and efficient transdifferentiation model, that is scalable and can readily incorporate multiple patient-derived dermal fibroblast lines, as well as efficiently convert to functionally active pan-neuronal cells in less time. The major advantage of our model is its ability to achieve α-syn aggregation induced cellular toxicity, a phenotype not observed in our iPSC-derived neuron models [36]. These findings highlight the importance of age-associated epigenetic changes retained in directly converted tNeurons, but largely erased during iPSC reprogramming, thus providing a valuable platform to investigate disease mechanisms and identify therapeutic targets.

## Methods

### Cell culture

Transdifferentiation protocol was standardized with dermal fibroblasts from 35-year-old female donor at Lonza. All patient derived dermal fibroblast lines from control and PD groups were obtained from Massachusetts Alzheimer Disease Research Center at Harvard Medical School/MGH (Grant number P30AG062421). All subjects were male and biopsies were collected postmortem from upper thigh region. Fibroblasts ranging from passage 1 to 2 were expanded in T75/T150 flasks with 2% FBS Lonza fibroblast growth media (CC-3132). Flasks were coated with Collagen 4 and Fibronectin dual coating both at a concentration of 50µg/ml. Once confluent, cells were lifted with 0.05% Trypsin and frozen in cryovials with CTS™ PSC Cryomedium. Fibroblasts used for Transdifferentiation and other experiments range within passage 3 to 5.

### Collagen 4/ Fibronectin coating

To prepare 1mg/ml of Collagen 4 stock solution, 5ml of cold sterile 0.25% acetic acid solution was added to 5mg of lyophilized Collagen 4 vial and dissolved overnight on shaker at 4C. On the day of coating, 50µg/ml working concentration was made with cold sterile 0.25% acetic acid solution. To prepare 1mg/ml of Fibronectin stock solution, 5ml of sterile water was added to 5mg of lyophilized Fibronectin vial and placed on bead bath for 30min at 37C. On the day of coating, 50µg/ml working concentration was made with sterile PBS. To coat the T75 flask, 10 ml of 50µg/ml collagen 4 working solution was added and placed on hood for 1 hr followed by 2 washes with PBS. Later the flask was coated with 10 ml of 50µg/ml Fibronectin working solution for 1 hr followed by 2 washes with PBS.

### Transdifferentiation

For direct neuronal conversion, dermal fibroblasts were plated on 28µg/ml Matrigel coated 6-well plate at a density of 200,000 cells/well in fibroblast media. One day later, REST shRNA-Dox Ngn2 all-in-one lentivirus was added at 2.5 MOI along with 3µg/ml of Polybrene in fibroblast media and centrifuged at 30C, 1000g for 1hr. To select the cells with the transgene, three days post lentiviral addition, 1µg/ml of puromycin was added to the fibroblast media. Five days post Puromycin selection, cells were lifted and plated on 28µg/ml of Matrigel coated half area 96-well plate (surface area – 0.16 cm^2^) at a density of 20,000 cells/well. To start the transdifferentiation, for the first 1 week, fibroblast media was changed to Neuronal conversion media (NCM) along with a cocktail of small molecules. Base media of NCM consists of Advanced DMEM/F12 and Neurobasal plus (1:1), 1% N2, 2% B27 plus VitA, 1x of Glutamax and Pen-Strep. Small molecules include 5uM of A83-01, 0.05uM of LDN193189, 1.5uM of CHIR, 1 uM of Purmorphamine, 5uM of Forskolin, 10uM of SB-431542, 1mM of VPA, 1µg/ml of Doxycycline. From week 2 onwards, NCM was replaced with Neuronal maturation media (NMM), which consists of Neurobasal plus, 1% N2, 2% B27 plus VitA, 1x of Glutamax and Pen-Strep. Along with the small molecule cocktail, growth factors including 10µg/ml of BDNF, 10µg/ml of GDNF, 200uM of ascorbic acid, 500uM of dcAMP and 1µg/ml of Laminin were added. From week3 onwards, small molecule cocktail was stopped, and NMM was supplemented with only Doxycycline, BDNF, GDNF, dcAMP, ascorbic acid and Laminin. For the first 2 weeks of the protocol, full media was changed every 2 days and for the rest of the protocol, half media was changed. To improve cell survival, 5uM of Y27632 was added to the media from week1 to 4 of the protocol. Cells were fixed at either week 4 or week 6 to 8 depending upon the experiment. If cells were cultured beyond 4 weeks of the protocol, then NMM was supplemented with only BDNF, GDNF, dcAMP and Laminin without Doxycycline.

### Immunocytochemistry, high content imaging and quantifications

For initial experiments to determine the expression of neuronal markers, cells were fixed with 4% paraformaldehyde for 10 min. For Bafilomycin and PD disease modeling experiments, cells were fixed with 100% methanol for 20min at -20C. For immunofluorescence, cells were permeabilized with 0.1% Triton X-100 in blocking solution for 1 hr. The following primary antibodies were diluted in the blocking solution and applied overnight at 4°C: chick anti-MAP2 (1:5000, Abcam, ab5392), Phalloidin 568 (1:1000, Invitrogen, A12380), mouse anti-TAU (1:500, Invitrogen, MN1000), chick anti-NEUN (1:1000, Millipore, ABN91), mouse anti-TUJ1 (1:500, Promega, G712A), rabbit anti-NGN2 (1:200, Cell signaling, 131445), mouse anti-SMI 312 (1:1000, Biolegend, 837904), rabbit anti-γ-H2AX (1:200, Cell signaling, 9718s), rabbit anti-GFAP (1:500, Dako Z0334), rabbit anti-LC3B (1:1000, Cell signaling, 3868), mouse anti-P62 (1:500, MBL, M162-3), and rabbit anti-pS129(1:3000, Cell signaling, D1R1R, 23706s). Fluorophore conjugated secondary antibodies (Jackson ImmunoResearch Laboratories) and DAPI were diluted in blocking solution and applied for 1 hr at room temperature. Cells were imaged at 20x or 40x using an Opera Phenix high content confocal microscope (Revvity, Shelton, CT) with at least 9 fields acquired per well. Quantification of marker areas or cells positive for stained markers was performed with algorithms made on the Harmony analysis software (Revvity).

### RNA Isolation and quantitative PCR

Total RNA was prepared from fibroblasts and transdifferentiated neuron cultures using the MagMAX™ mirVana™ Total RNA Isolation Kit (Thermo Fisher) according to the manufacturer’s instructions. Reverse transcription was performed with Superscript IV VILO (Thermo Fisher) in a 20 μl reaction with 16 μl per sample.

The cDNA yield for each reaction was determined using Quant-iT™ OliGreen® reagent (Thermo Fisher). Samples were subjected to qRT-PCR analysis using the Biomark HD high throughput platform (Standard BioTools). Briefly, cDNA was preamplified for 15 PCR cycles in a multiplex fashion using a panel of 48 Taqman assays including 7 housekeeping genes. Following tenfold dilution with water, the preamplified samples were prepared for loading onto the integrated fluidic circuit in accordance with the manufacturer’s protocol. Data analysis was performed using the GenEx Professional software package, version 6 (MultiD Analyses AB). Starting with the raw Ct values, the Normfinder feature of the software was used to identify the most robust normalization scheme, resulting in the use of the most stable transcripts to convert raw Cts into delta Ct values (referred to as global normalization).

### Calcium imaging

Fibroblasts were plated onto a 96-well plate at a density of 40,000 cells per well and then transdifferentiated for 3 weeks. Neurons were then infected with Incucyte Neuroburst Orange Lentivirus (Sartorius, cat #4736), a genetically encoded orange fluorescent calcium indicator (mRuby-based) driven by a synapsin promoter. 5ul of Neuroburst lentivirus was added to each well and then removed after 24 hours by performing a full media exchange. Cultures were subsequently maintained over development with 50% media exchanges twice per week.

Activity-induced changes in fluorescence were captured on an Incucyte® SX5 Live-Cell Analysis System (Satorius, Cat. #4816) coupled with the Incucyte® Neuronal Activity Analysis Software Module (Satorius, Cat. #9600-0032). Images were acquired in the phase and orange channels using a 4X objective, at a rate of 3Hz for 3 minutes, with scans taken once per well every 24 hours. The number and fluorescence intensity of active neurons were then quantified for each well over the 50-day recording period, with an active neuron defined as a dynamic increase in fluorescence intensity above a threshold of 0.1 OCU.

### Multi electrode array

A Cytoview MEA 24-well plate (Axion Biosystems M384-tMEA-24W) was coated with 0.1% Polyethyleneimine (PEI) solution in borate buffer 1 day prior to seeding the cells. 10uL PEI was pipetted into the center of each well to selectively cover the electrodes, and the plate was then incubated for 1 hour at 37C, followed by removal of the PEI by washing each well 3 times with 200uL sterile water. Wells were then completely dried by leaving the plate in a cell culture hood overnight, with the lid removed to enable complete evaporation of any residual water. The following day, fibroblasts that had been transdifferentiated over the preceding 3 weeks were lifted with 0.25% Trypsin EDTA, centrifuged and counted. 80,000 transdifferentiated neurons and 10,000 mouse astrocytes were concentrated into 40ul of media containing Matrigel (final concentration of 28µg/mL). The 40uL of cell mix were then pipetted directly onto the electrodes within the center of the wells and then incubated at 37C for 1 hour to enable the neurons to adhere to the electrodes. NMM media was then added gently to each well to a final volume of 300uL, and cultures were subsequently maintained over development through 50% media exchanges performed twice per week.

Electrical activity was acquired using a Maestro Pro MEA system (Axion Biosystems) and Axis Navigator software. Neuronal cultures were acclimated to the MEA 10 minutes before data acquisition and were maintained at 37C under 5% CO2 throughout. Neuronal activity was recorded for 5 minutes, twice per week, over the course of neuronal maturation. The data was acquired at a sampling frequency of 12.5 kHz, using a Butterworth band-pass filter (200–3,000 Hz) and adaptive spike detection threshold set at 6 x standard deviation of the noise. An active electrode was defined as a mean firing rate greater than 5 spikes/min, and the mean firing rate across active electrodes (weighted mean firing rate) was analyzed to quantify overall changes in neuronal firing over the course of neuronal maturation. Additionally, the burst frequency (number of bursts per minute) was quantified, with a burst defined as a minimum of 5 spikes with a maximum inter-spike-interval threshold of 100ms.

<u>Lentivirus preparation:</u> In brief, HEK293T cells were plated in a 10-cm dish and co-transfected with lentiviral transfer vector, Cellecta lentiviral packaging mix (CPCP-K2A), Fugene 4k transfection agent (E5911) and Optimem followed by full media change the next day. The supernatant was collected 72 hours after the transfection, centrifuged and filtered through 0.45-μm PES membranes. Lentivirus further purified by ultracentrifugation at 107,000 g for 2 hrs at 4C. The pellet was resuspended in fibroblast medium with 2% FBS, and small aliquots were snap-frozen and stored at −80 C.

## Acknowledgements

We thank Daniel Apicco from movement disorders group at Abbvie for suggestions in A53T-GFP transduction experiments. We thank Jessica Chang from movement disorders group at Abbvie for suggestions in autophagy experiments.

## AbbVie Disclosure statement

Raghu Ram Katreddi, Yvonne E. Moore, Qing Liu, Kyong Nyon Nam, Jan Stoehr and Melanie S. Brennan are or were employees of AbbVie at the time of the study. Angelica Gaona is a doctoral student at Mayo Clinic, Jacksonville, FL. Derek H. Oakley and Bradley T. Hyman are employees of The Mass General Institute for Neurodegenerative Disease at Massachusetts General Hospital, Boston, MA. The design, study conduct, and financial support for this research were provided by AbbVie. AbbVie participated in the interpretation of data, review, and approval of the publication. No honoraria or payments were made for authorship.

## Description of Additional Supplementary Files

**<u>Supplementary Movie1</u>:** Calcium imaging demonstrating functional activity of tNeurons transduced with Incucyte Neuroburst Orange Lentivirus.

**<u>Supplementary Movie2:</u>** Multi electrode array recording showing functional activity of tNeurons plated along with astrocytes on Cytoview MEA 24-well plate

---

**Supplementary Figure 1:**
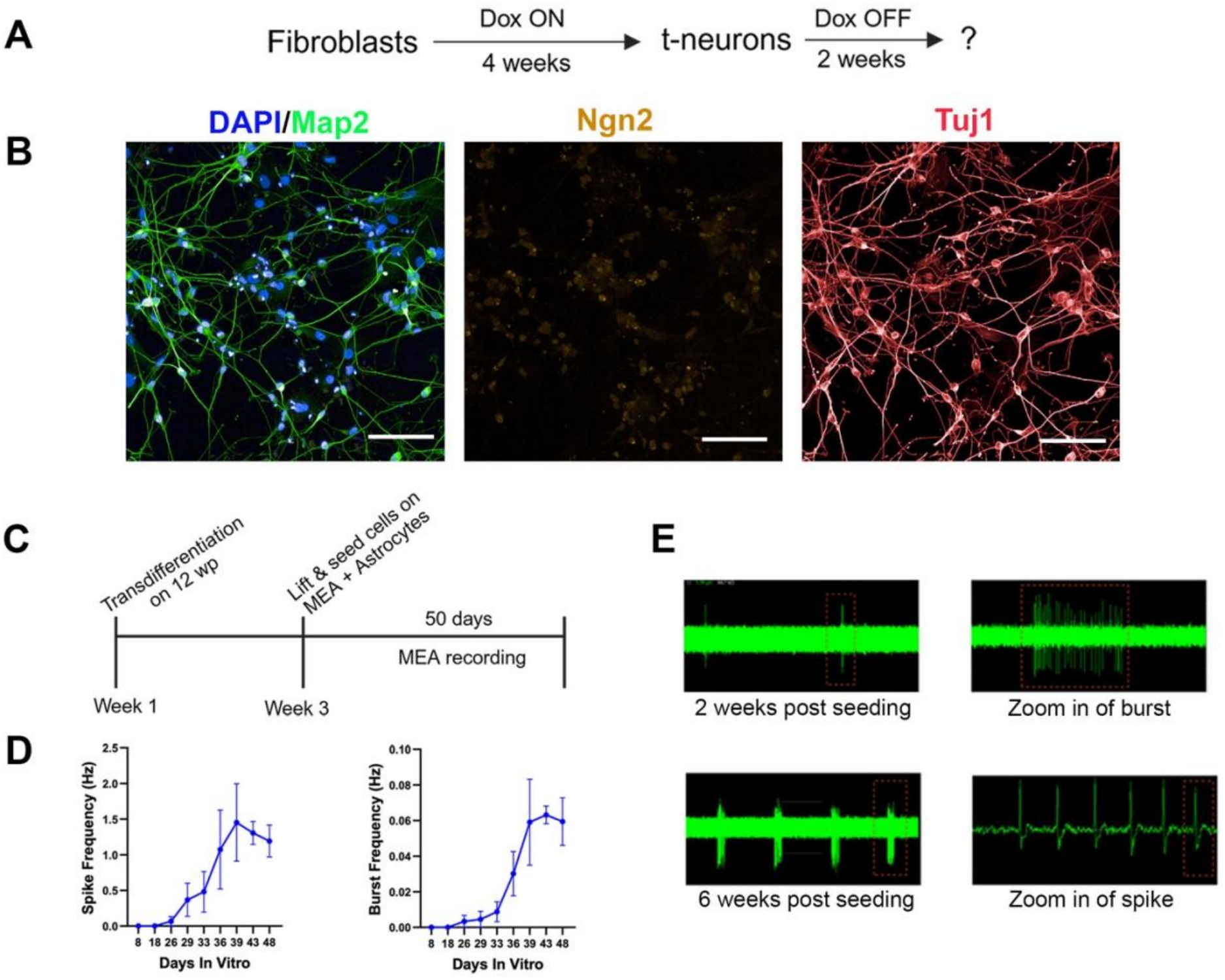
**A)** Schematic illustrating the timeline of the experiment in which doxycycline was stopped adding after 4 weeks of the transdifferentiation protocol and cells were fixed 2 weeks later. **B)** Triple immunofluorescence of MAP2, NGN2 and TUJ1 on the converted neurons at 6-week stage demonstrating that converted neurons continue to express neuronal markers even after NGN2 induction was discontinued. **C)** Timeline of the multielectrode array experiment (MEA), in which cells were lifted at 3 weeks of the protocol and replated on MEA wells along with rodent astrocytes. **D, E)** MEA activity showing that tNeurons generate spontaneous spikes and bursts confirming functional maturation. Scale bars represent 100 µm.

**Supplementary Figure 2:**
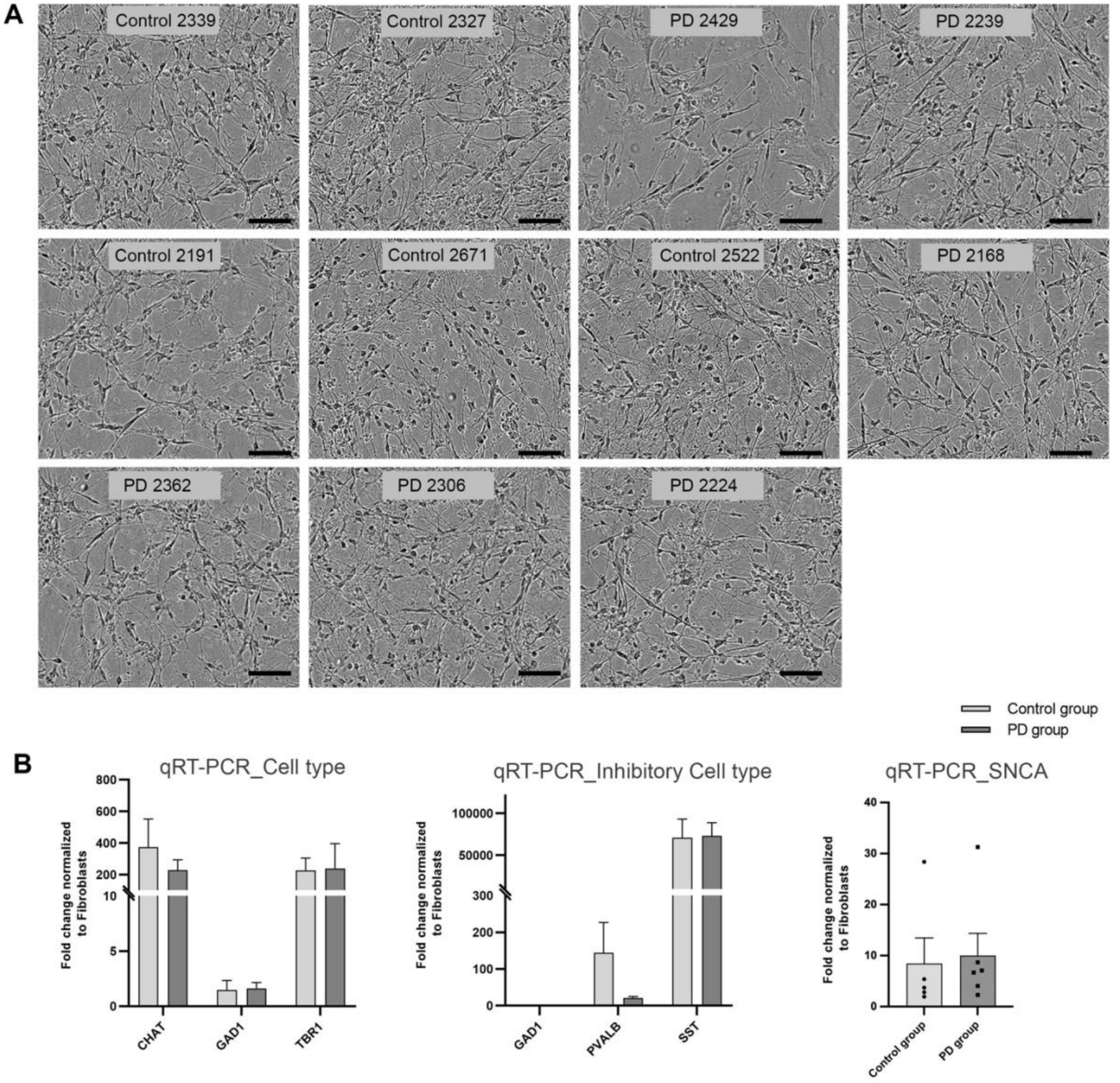
**A)** Phase contrast images of converted neurons of all 11 patient lines at 4-week stage of the transdifferentiation. **B)** Bar plot showing qPCR expression analysis of different neuronal subtype markers and SNCA gene in the converted neurons at 4-week stage of the transdifferentiation protocol. Scale bars represent 100 µm.

**Supplementary Figure 3:**
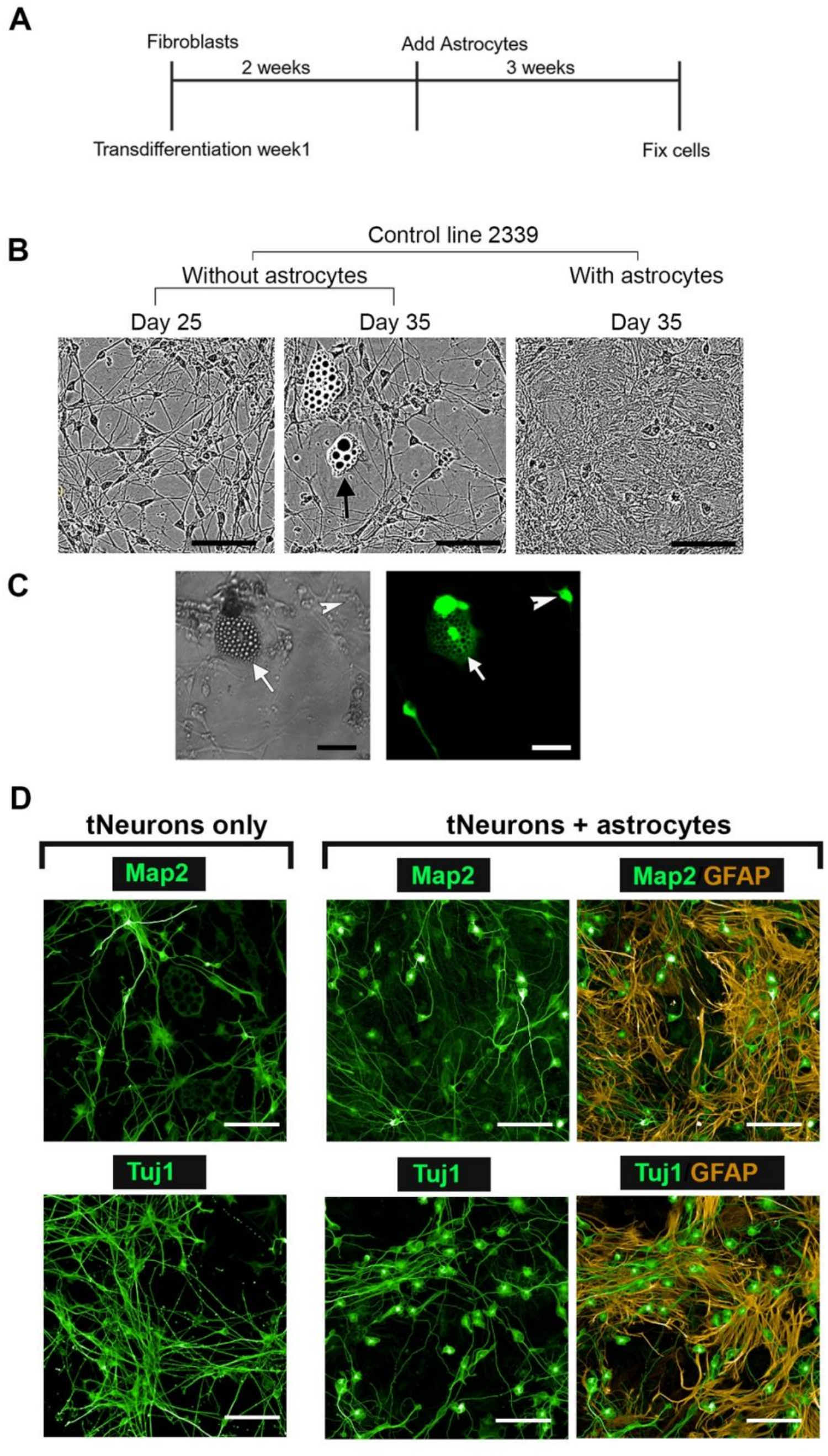
A) Schematic illustrating the timeline of the experiment. After 2 weeks of transdifferentiation, mouse astrocytes were added on top of the converting tNeurons and fixed after 3 weeks. B) Phase contrast images of control line 2339 with and without astrocytes, where the arrow highlights the droplet-like structures formed at day 35 without astrocytes. C) Control GFP lentivirus transduction experiments, based on the morphology of transduced cells, show that the droplet-like structures are formed from non-neuronal cells that failed to convert to tNeurons. Arrow highlights the GFP transduced droplet-like structures whereas notched arrowhead shows the GFP transduced tNeuron. D) First column images show Map2 and Tuj1 immunofluorescence on patient derived tNeurons at 6 weeks of transdifferentiation protocol without any astrocytes. Second and third column images show Map2 and Tuj1 immunofluorescence along with GFAP on patient derived tNeurons and mouse astrocytes co-cultures at 6 weeks of transdifferentiation protocol. Scale bars represent 100 µm.

**Supplementary Figure 4:**
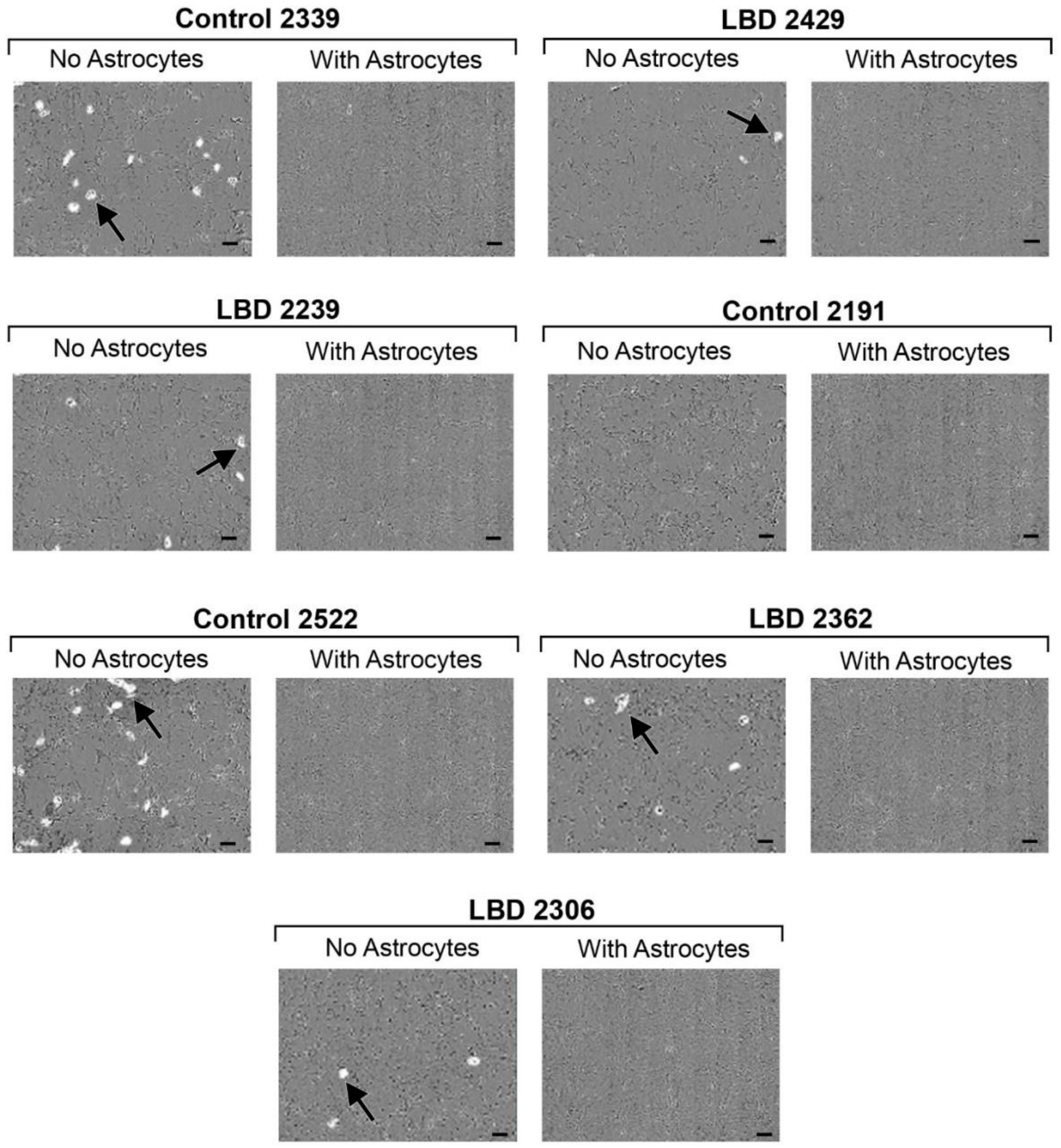
Phase contrast images of converted tNeurons of 7 patient lines with and without astrocyte addition at 5-week stage of the transdifferentiation. Arrows show droplet-like structures.

**Supplementary Figure 5:**
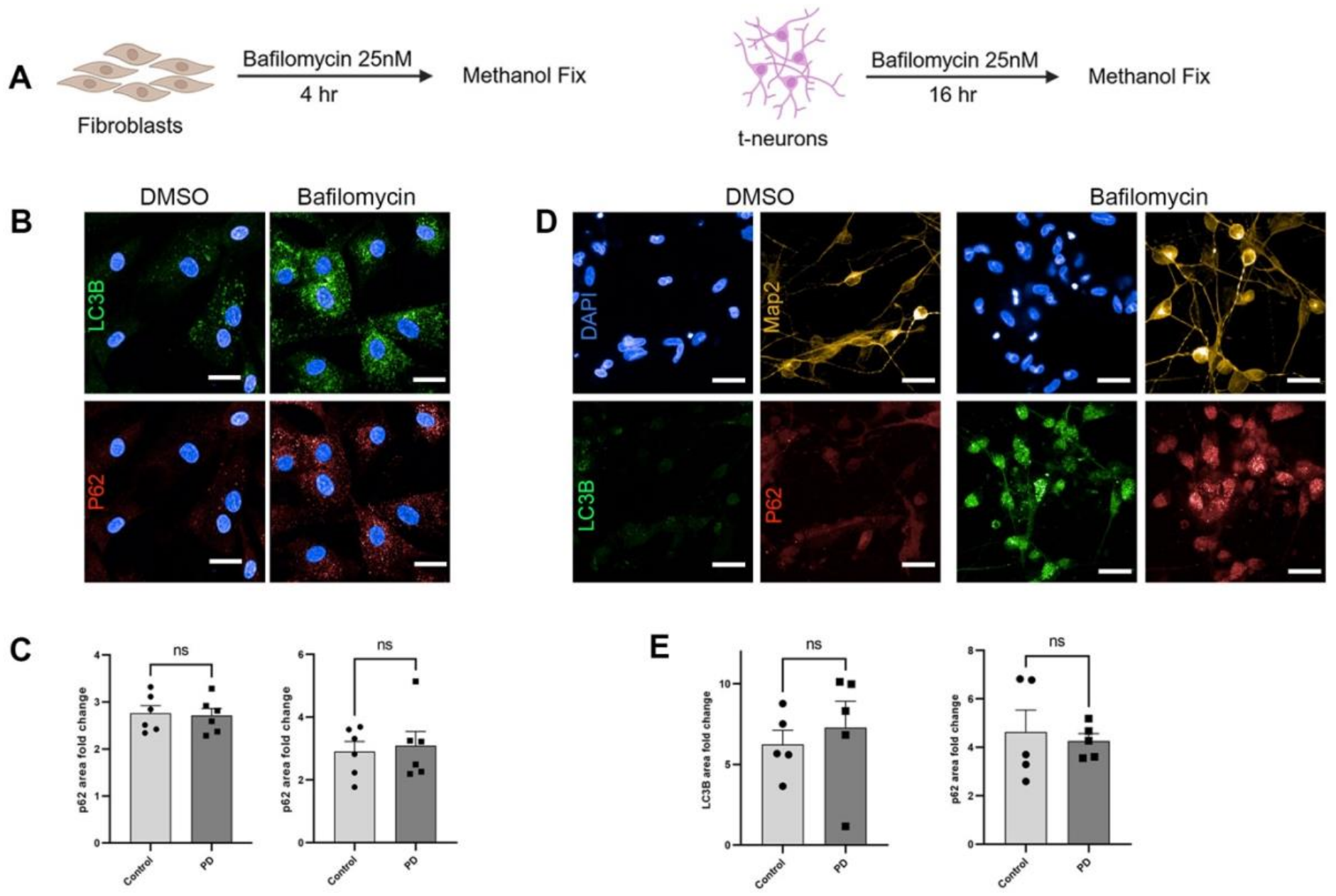
**A)** Schematic illustrating the timeline of autophagy flux assay in fibroblasts and transdifferentiated neurons. **B)** LC3B/p62 double immunofluorescence staining showing inhibition in autophagy after Bafilomycin treatment in patient fibroblasts. **C)** Bar plot showing no significant difference in LC3B and p62 fold changes in the patient fibroblasts between control and PD groups after Bafilomycin treatment. **D)** LC3B/Map2/p62 triple immunofluorescence staining showing inhibition in autophagy after Bafilomycin treatment in patient tNeurons. **E)** Bar plot showing no significant difference in LC3B and p62 fold changes in the patient tNeurons between control and PD groups after Bafilomycin treatment. Scale bars represent 25 µm.

## Notes

### Competing Interest Statement

The authors have declared no competing interest.

### Funding

- AbbVie (United States)

